# Melanopsin provides the principal signal for reflexive squinting to bright light in humans

**DOI:** 10.64898/2026.12.07.771999

**Authors:** Samantha A Montoya, Ruby Bouhassira, Zachary Kelly, Geoffrey K Aguirre

**Affiliations:** Department of Neurology, Aguirre Center for a Healthy Visual Diet, Perelman School of Medicine, University of Pennsylvania, Philadelphia, PA 19104

**Keywords:** photophobia, melanopsin, ipRGC, silent substitution

## Abstract

Bright light elicits discomfort and reflexive squinting. In the rodent, melanopsin-driven, M1 intrinsically photosensitive retinal ganglion cells (ipRGCs) contribute to light avoidance, and this response is modulated by opponent cone inputs. We tested if this same circuitry controls the light-evoked squint response in humans using a novel paradigm. Ten participants viewed a binocular, spatially uniform field of light while infrared cameras recorded the distance between the eyelids. We first measured squint as a function of broad-band illuminance and identified the 50% eye-closure threshold (∼3400 lux). Around an uncomfortably bright background in this range (7000 lux), we then presented slow (1/60 Hz) silent-substitution spectral modulations that targeted melanopsin and the cone photoreceptors alone and in combination. Participants performed a dimming-detection cover task during these measurements. Despite being minimally visible, modulations in melanopsin contrast produced a substantial, phase-delayed change in eye closure. S-cone contrast produced a small but paradoxical effect: increasing S-cone stimulation relaxed the eye, an effect not explained by melanopsin tristability. These findings implicate the M1 ipRGCs as the predominant source of signals for reflexive squinting in humans. Cone-based luminance evoked a small, anticipatory squint response that was additive to the effect of melanopsin, suggesting an additional signal component carried by the classical retinal ganglion cells. Overall, our study establishes functional homology between rodent light avoidance and human visual discomfort. By defining the photoreceptor weights governing this reflex, these results provide an objective framework to characterize clinical photosensitivity and to guide targeted spectral interventions.

**Significance Statement:** The retinal origins of the squint response to bright light are not well understood. While the cone photoreceptors signal visible changes in brightness, we show that a distinct class of retinal neuron drives reflexive squinting to bright light in people. The intrinsically photosensitive retinal ganglion cells (ipRGCs) express the light-sensitive protein melanopsin and receive opposing inputs from cones. Manipulations of light that activate melanopsin evoke a robust squint effect. Conversely, stimulating S-cones (which inhibit the ipRGCs) relaxes the squint response. Notably, the visible component of brightness has only a small effect upon squinting. Identifying the ipRGCs as the primary driver of squinting in bright light provides a framework for designing targeted spectral filters with the potential to relieve light sensitivity.

## Introduction

Exposure to bright light causes people to blink and squint their eyes (1). This response is reflexive and difficult to suppress, as most of us have experienced when trying to take a group photo while facing towards the sun. While transient blinking is induced by a rapid increase in illumination after dark adaptation (the “dazzle” reflex), a persistent squint response is maintained over longer periods for sufficiently strong light sources despite adaptation (1). Formal examination of this behavior has shown that activity of the orbicularis oculi (the circular muscle that closes the eyelids) as measured by electromyography is proportional to light intensity (2, 3), as is the frequency of blinking (4). Here, we group blinking and squinting under the common term of reflexive eye closure. The degree of reflexive eye closure is proportional to ratings of discomfort provided by observers (3), and discomfort, in turn, has been found to be proportional to the log of stimulus intensity (2, 3, 5, 6) and to the spatial extent of light (7). Long-duration (>1 second) binocular stimuli are more effective than monocular stimuli in evoking reflexive eye closure (8), and this accords with the familiar experience of closing one eye to reduce the discomfort experienced in an overly bright environment.

There is evidence that the sensation of somatic discomfort induced by bright light is mediated by the intrinsically photosensitive retinal ganglion cells (ipRGCs) which express the photopigment melanopsin. Rodent models implicate the ipRGCs in light-avoidance behavior: mice with intact rods and cones but lacking melanopsin spend a more time in brightly lit spaces (9–11). The mammalian retina includes at least 6 distinct subtypes of ipRGC, which differ in morphology, electrophysiological properties, and circuitry. The M1 ipRGCs mediate light avoidance behavior in mice (9, 12), in addition to pupillary constriction and circadian photoentrainment (13). This ipRGC class receives opponent cone inputs, including inhibitory input from S-cones and excitatory input from L and M cones (in primates), which modulate light-evoked signaling (14). Separate manipulation of S and L cone signals in mice have been shown to correspondingly reduce and enhance light avoidance behavior (12, 15).

Narrowband light sources and spectral isolation techniques have been used to target melanopsin and other photoreceptor classes to study this system in humans. Observers report that stimuli designed to increase the melanopsin isomerization rate are unpleasant or uncomfortable to view (5, 16, 17). These studies provide support for the idea that ipRGCs are a source of discomfort signals from light in people as well as rodents. A limitation of this prior work, however, is that the stimuli used were brief pulses of light presented against low illuminance backgrounds. In contrast to the steady-state light exposure paradigms studied in mice, these pulsed stimuli may evoke a transient “dazzle” response and are overall below the illuminance range that is typically uncomfortable for people to view. Furthermore, discomfort has often been measured by subjective report, which can be influenced by attention, expectation, response bias, and individual differences in interpretation. An exception is a study by Zele and colleagues that measured orbicularis electromyography in response to narrow-band light pulses and in model fitting found evidence for a mixed contribution of cone and melanopsin signals to eye closure (17).

Here, we directly tested if signals arising from M1 ipRGCs drive human eye-closure responses in the setting of adaptation to a high photopic level that produces discomfort. We used a full-field, binocular, bright adapting background that evokes reflexive eye closure (Figure 1). Around this background, we delivered spectral modulations to selectively target melanopsin, the cones, and their combination while holding other photoreceptor excitations constant. Our measurements of the blinking and squinting evoked by these stimuli allowed us to test for a pattern of responses specific to the M1 ipRGC photoreceptor circuitry.

**Figure 1:**
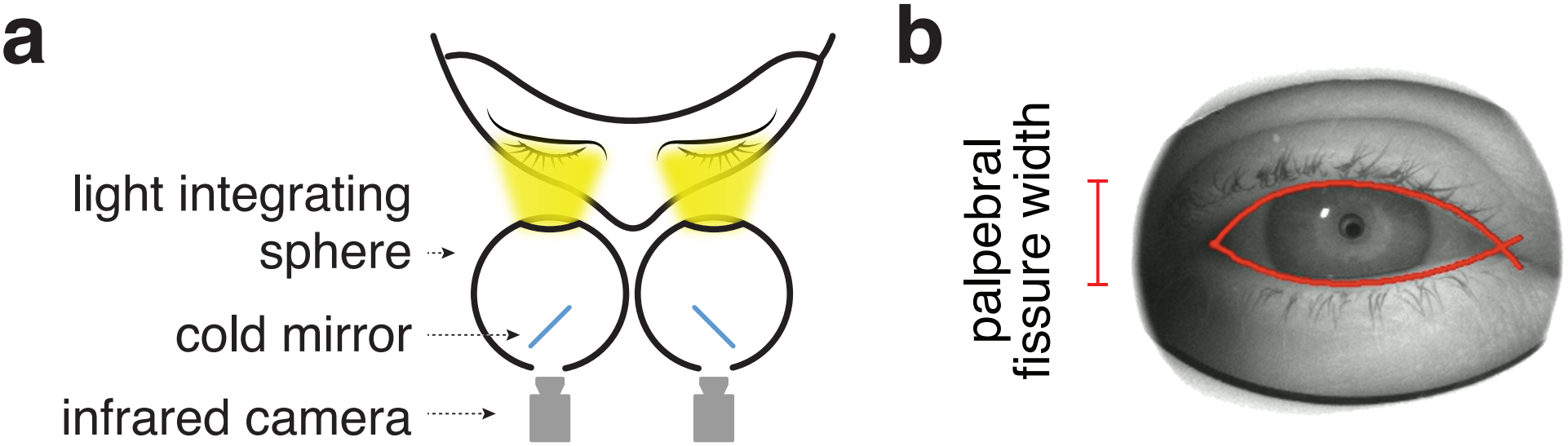
Methods to test squint response to varying light modulations. (a) Observers gazed into light integrating spheres while infrared cameras recorded 180 frame-per-second video of the eyes from behind angled cold mirrors. (b) Infrared video of the eyes was processed to label the boundary of the upper and lower eyelids. The distance between the highest and lowest points of the eyelids was used to calculate the vertical width of the palpebral fissure in each frame of a recorded video.

## Results

### A log-linear eye-closure response to increasing illuminance in the steady-state

We first examined the relationship between light intensity and reflexive eye closure by recording infrared video of the eye during the presentation of binocular, spatially uniform, full-field light stimuli that were logarithmically spaced in illuminance and counterbalanced in order (Figure S1). During these measurements, participants engaged in a cover task in which they were instructed to detect a brief (250 ms), intermittent dimming of the stimulus field by pressing a button on a game pad. The proportion of eye openness was obtained for each trial during a 1-second dark baseline and a subsequent 30-second period that presented a light stimulus (Figure 2a). The transition from darkness to light triggered an immediate reduction in eye openness. This was followed by a 2-3 second period of partial relaxation of the eye (following an exponential profile) to a plateau level that then demonstrated a slow, linear adaptation behavior over the remainder of the trial (Figure 2b). We obtained the mean amplitude of eye closure across participants for the relatively steady-state period between 5 and 30 seconds. This response was systematically related to stimulus illuminance and was well-described by a log-linear logistic function (Figure 2c); the corresponding response during the five seconds of stimulation is shown in Figure S2. The mean threshold for 50% closure of the eye across participants was 3,400 lux. Substantial, well-measured individual variability was also observed, with individual 50% closure thresholds spanning more than a log unit range (460 to 12,000 lux; Figure S3).

**Figure 2:**
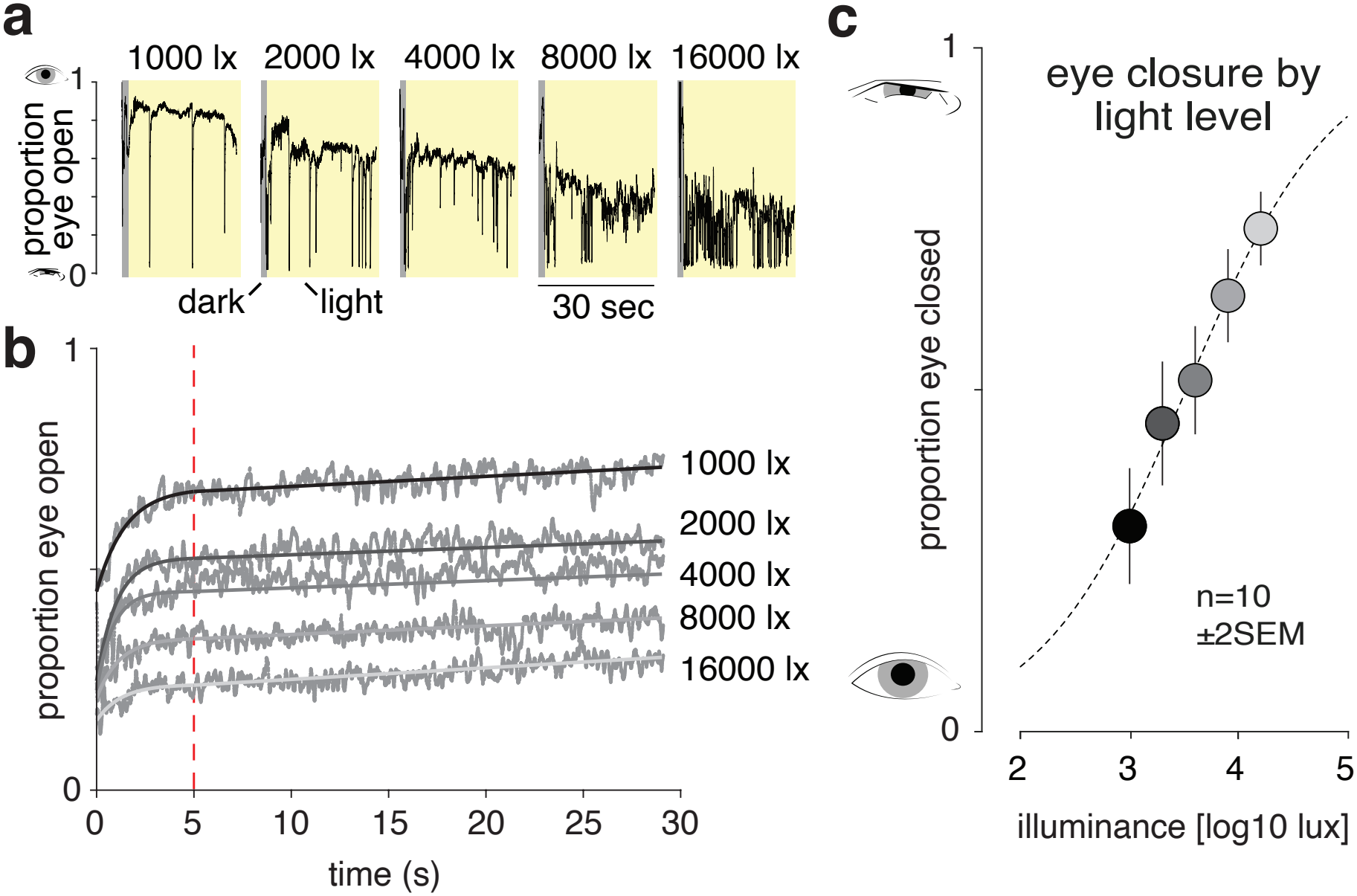
Eye closure as a function of illuminance. During twenty-six, 30 second trials, the stimulus spheres transitioned from darkness to one of 5 log-spaced illuminances between 1000 and 16000 lux. (a) Example single trial data from one participant are shown. The proportion of eye openness is plotted over time for each light level. Transient blinks can be seen in addition to an overall narrowing of the palpebral fissure as the light level increases. (b) Average time-series of eye openness across trials and participants for each light level. The responses over time are well-described by exponential decay followed by linear drift (lowest illuminance fit line shown in black, highest illuminance shown in light gray). The transient adjustment period, or “dazzle” response, is defined as the first 5 seconds of the trial, and the sustained response is defined from 5 seconds until the end of the trial, denoted with the dashed vertical line. (c) The data from the sustained response period were further averaged across of all trials at each illuminance level (dots show mean ± 2SEM across participants), expressed as eye closure (1-openness), and plotted against log_10_ illuminance. The proportion eye closure was fit by a two-parameter logistic function (dashed line).

### Eye-closure in response to spectral modulations supports a role for the M1 ipRGC

Experiment 1 established that variation in overall light level in the steady-state modulates reflexive eye closure. Next, we tested if signals from the melanopsin-containing ipRGCs contribute to this response. M1 ipRGCs combine intrinsic melanopsin phototransduction with excitatory input from L and M cones (via ON diffuse bipolar cells) and inhibitory inputs from S cones via amacrine cells (14). Consequently, if M1 ipRGCs mediate reflexive eye closure, selectively increasing activation of melanopsin (while holding cone excitation constant) should elicit a robust response. Interestingly, the antagonistic inputs from the L+M vs. S cones predict that a change in cone-only luminance (LMS) should cancel out and have little effect on eye closure. S-cone contrast inhibits M1 ipRGC activity and would thus be expected to *suppress* the reflexive eye closure response. We defined a “background” spectrum of light with a measured illuminance (7164 lux, on average) within the steep regime of the eye closure response function from Experiment 1 (Figure 2c). Around this background, we generated bipolar, silent-substitution modulations that targeted different photoreceptor pathways related to the M1 ipRGC (Figure 3a, S4). One modulation produced nominally isolated stimulation of melanopsin (Figure 3b). An S-cone modulation was designed to target the opponent, S–LM cone inputs to the M1 ipRGC, while an achromatic, LMS modulation produced a nominally pure change in luminance as carried by the classical magnocellular pathway. Finally, a “Light Flux” modulation combined melanopsin and LMS stimulation. Participants were exposed to these spectral modulations as they followed a slow (1/60 Hz) sinusoidal temporal profile, at two different contrast levels (Figure 3c). During these trials, participants performed an unrelated dimming-detection task.

**Figure 3:**
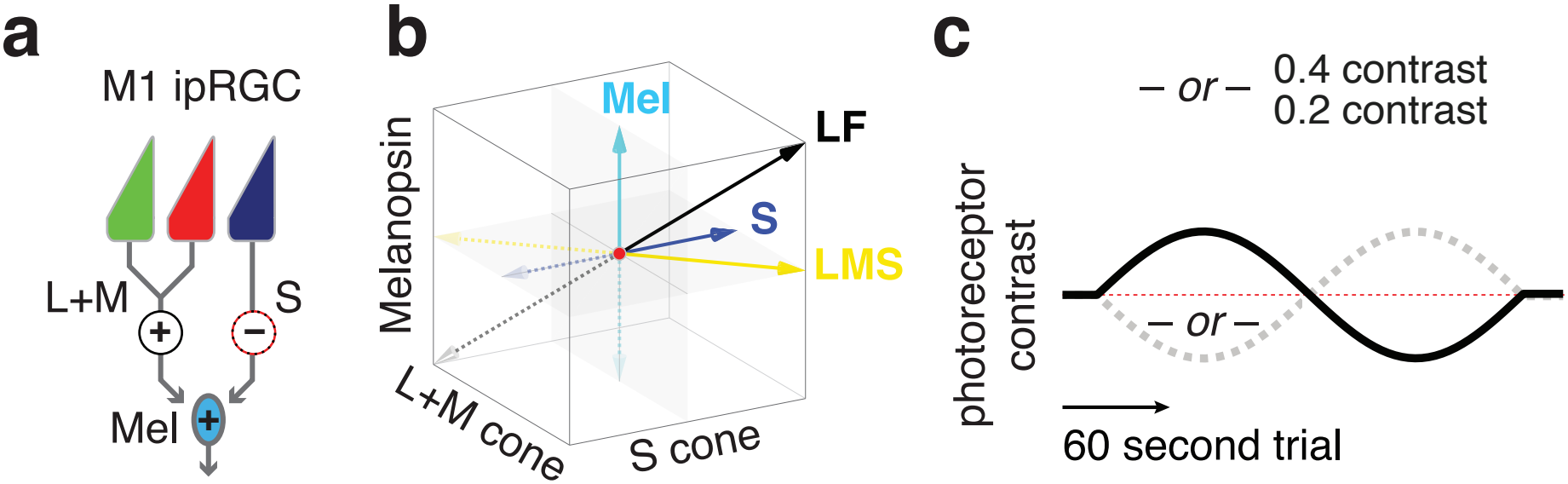
Methods to test eye closure response to photoreceptor contrast modulations. (a) In addition to intrinsic signals from melanopsin, M1 ipRGCs receive opponent input from cones. Specifically, L + M cones are excitatory while S cones are inhibitory. (b) The photoreceptor directions of interest were Light Flux (LF, black), Mel (cyan), LMS (yellow), and S (blue) which are illustrated in a 3-dimensional space of orthogonal photoreceptor mechanisms centered at the photopic background around 7000 lux (red dot). A bipolar temporal modulation of the spectrum around the background increased (solid arrows) and decreased (dashed arrows) contrast on the targeted photoreceptors. (c) During each 60-second trial, nominal contrast on a targeted photoreceptor direction followed a sinusoidal profile, with the phase (0 -solid line; π -dashed gray line) and Michelson contrast (0.4 or 0.2) varying across trials.

A slow, sinusoidal modulation in Light Flux (LF) produced a corresponding sinusoidal change in eye closure over time (Figure 4a). Specifically, the multiplicative increase in the overall power of the light spectrum evoked an increase in eye closure, and as the spectrum was scaled down, there was a reduction in eye closure. The amplitude of this eye closure response scaled with the contrast of the stimulus modulation (Figure 4b). A spectral modulation that targeted melanopsin produced an eye closure response that was somewhat reduced in amplitude as compared to the response to Light Flux (Figure 4c,d). While intuition might suggest that visibly brighter light ought to provoke greater discomfort, the stimulus that targeted a pure change in cone-based luminance (LMS) produced a small eye closure response, with an inconsistent direction of effect across contrast levels (Figure 4e,f). This minimal response, however, is consistent with the extrinsic circuitry of the M1 ipRGC, in which L+M and S cone inputs are in opposition. Finally, increasing S cone activation is expected to inhibit signaling from the M1 ipRGC. Consistent with this, an isolated S-cone modulation produced a small, anti-phase eye-closure response (Figure 4g,h). This negative S-cone effect was replicated in a third experiment using an even higher contrast S-cone stimulus in 10 individuals, producing an anti-phase response of slightly greater magnitude (Figure S5). For all stimulus conditions, eye closure responses were measured with high reliability in individual subjects (Figure S6).

**Figure 4:**
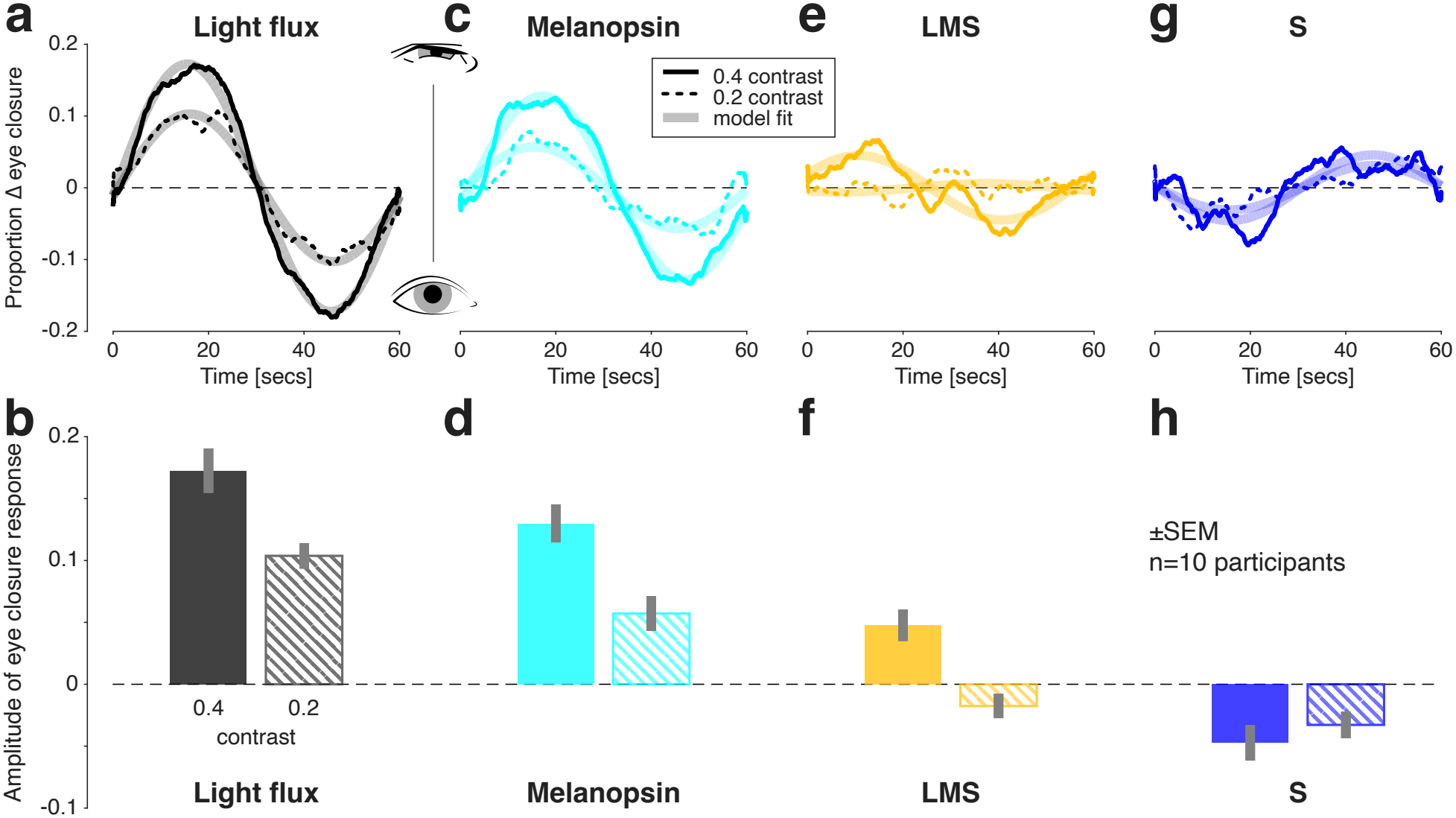
Eye closure in response to photoreceptor contrast modulations. The change in eye closure (relative to the mean palpebral fissure width) was temporally smoothed, averaged across repeated trials, phases (by inverting antiphase trials), and participants for each condition. (a, c, e, g) Proportion change in eye closure is plotted as a function of time for Light Flux (LF, black), Mel (cyan), LMS (yellow), and S (blue). The response to low contrast (0.2) is plotted with dashed lines and high contrast (0.4) is plotted with solid lines. Fourier fits to the data are plotted in translucent lines. (b, d, f, h) The amplitude of the change in eye closure induced by each stimulus type (as assessed by Fourier fit) is shown as bar plots for high (solid) and low (striped) contrast for each photoreceptor direction. Gray error bars indicate ±1SEM across participants.

### Phase variation in squint response supports an M1 ipRGC mechanism

We investigated whether the latency of the eye closure response would reveal the known differences in temporal kinetics of melanopsin as compared to cone signaling (18). The phase of the Fourier fit provides a measure of the temporal alignment between the spectral change and the squint response, with negative values indicating a lag and positive values indicating a lead (anticipation) of the light change. Given the greater available signal to noise, we examined the phase of squint response to the higher contrast (0.4) stimulus modulations. The squint response to the LMS modulation was found to precede the change in the spectral content of the light source (32.6°, leading by 5.44 s), while the squint response to melanopic contrast followed the modulation (-6.6°, lagging by 1.09 s). These findings are consistent with the slow kinetics of melanopsin signaling as compared to (for example) parasol retinal ganglion cells. The Light Flux modulation combines melanopsin and LMS contrast, and we considered the possibility that the response to Light Flux reflects the vector addition of separate LMS and melanopsin signals. Addition of the separately measured melanopsin and LMS responses well-predicts the response measured for the Light Flux stimulus in both amplitude and phase (LMS + Mel amplitude = 0.17, phase = 3.3° vs. LF amplitude = 0.17, phase = 2.7°). Finally, responses to the S modulation were almost perfectly out of phase with the stimulus (177.1°, lagging antiphase by 0.48 sec).

### The anti-phase response to S-cone spectral modulation is not explained by melanopic tristability

We considered the possibility that the response to stimuli that target the S-cone in fact reflects a direct effect of this spectral change upon melanopic excitations by altering the state of the melanopsin molecule. Mammalian melanopsin has three states: R (11-cis) is the ground state, in which melanopsin is silent; metamelanopsin (M, all-trans) is the signaling state; and extramelanopsin (E, 7-cis) is an inactive state (19). To determine whether conversion to and from either of the silent states might impact melanopsin signaling, we modeled how the proportion of melanopsin in each state would change from a stable baseline at our background settings to the maximum and minimum of the sinusoidal contrast modulation (20).

As expected, both the Light Flux and Mel modulations produced a substantial change in the resting (R) and signaling (M) forms of melanopsin, with the positive arm of the modulation converting more resting state melanopsin to signaling metamelanopsin. The LMS modulation had almost no effect on the modeled proportion of melanopsin in the three states. The S modulation produced a very small change in the proportion of melanopsin and metamelanopsin, which was in the same direction as the melanopsin targeting modulation. Thus, the eye closure response to isolated S-cone stimulation cannot be explained by a melanopsin tristability effect, which would predict (if anything) more eye closure during the positive arm of the modulation as compared to the negative arm. None of the modulations had a notable effect on the proportion of extramelanopsin.

## Discussion

Our results indicate that signals arising in the M1 ipRGCs are the primary driver of reflexive eye closure to bright light in humans. We studied eye closure behavior to photoreceptor-directed modulations around an uncomfortably bright background and found that targeted increases in melanopsin contrast in this setting produce a substantial increase in eye closure. The approximately 1-second delay in the melanopsin-driven response is consistent with the intrinsically slow activation and deactivation kinetics of melanopsin driven-responses in the ipRGCs, which integrate light over longer time scales than the cone pathways (13, 18, 21).

Similar delays and prolonged response dynamics have been described in the pupil, for which melanopsin-directed stimuli produce longer response latencies and more sustained constriction as compared to cone-directed stimuli (22–24).

We also found a pattern of squint responses to isolated cone stimulation that is consistent with the opponent L+M and S extrinsic cone inputs to the M1 ipRGCs. Specifically, S-cone stimulation elicits an anti-phase response, suggestive of the known inhibitory S-cone input to M1 ipRGCs. An isolated LMS modulation produced only small changes in squinting and blinking that were variable across contrast levels. This result is consistent with the cancellation of nearly equal (14) but opponent L+M and S inputs.

A nuance of our results is that eye closure responses to high-contrast LMS stimulation phase-led the stimulus change. While extrinsic cone inputs to the M1 ipRGC evoke more rapid and transient responses than do melanopsin signals (14), it is difficult to account for an anticipatory response by this pathway. The cone-isolating luminance modulation produces a readily apparent change in the brightness of the stimulus, while the melanopsin-directed modulation is visually quite subtle. Consequently, the eye closure behavior we measure to cone-based luminance could reflect a classical-RGC driven component. In support of this idea, we find that the response to Light Flux stimulation is well described by the complex vector sum of the LMS and melanopsin responses. Reflexive eye closure to natural broadband illumination may reflect a combination of rapid cone-based prediction and slower melanopsin-driven signaling.

### Dazzle and Action Spectra

A distinctive feature of our study is the examination of a slow modulation of eye closure during a state of adaptation to a bright background, thus removing the transient responses evoked by a sudden increase in light intensity. The distinction between transient and sustained squint behavior may be seen in the measurements from Experiment 1. A step-change in illuminance from a dark background evokes transient eye closure that resolves over seconds to a sustained level. Similar to prior studies (8), we find that both the transient and sustained components have a log-linear relationship to illuminance, albeit with different slopes (Figure 2c, S2). Prior work further suggests that this transient component contains both an immediate “startle” element, and a slower “dazzle” response that evolves over more than a second (8, 25).

Previous studies of the photoreceptor basis of discomfort and squint have primarily measured these transient responses following pulsed, narrow-band stimuli from a dark background. These responses are used to measure an “action spectrum”: the relative effectiveness of light of different wavelengths in evoking a threshold level of reported discomfort (26) or eye closure (6). Figure 7 (diamonds and squares) presents results from two studies of this kind. These data produce a broad action spectrum that has been attributed to the combined effect of a melanopic and luminance mechanism. The action spectrum implied by the photoreceptor weights we measure in our study (red line) is much narrower, reflecting a primary effect of melanopsin with only small contributions from cone photoreceptors. Whether the transient eye closure response to an L+M signal observed in prior studies is carried by extrinsic ipRGC inputs or other classes of retinal ganglion cells remains to be determined.

**Figure 5:**
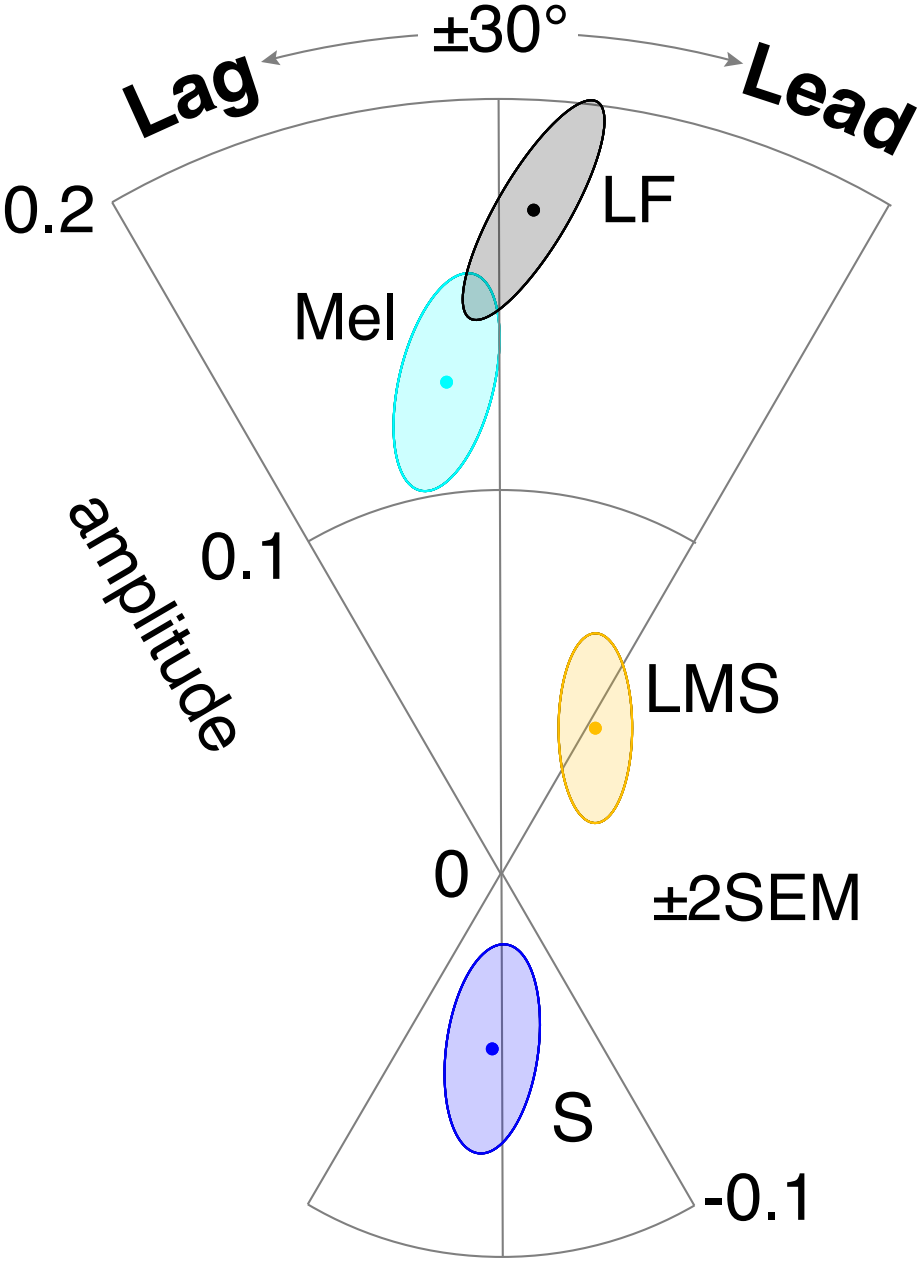
Phase and amplitude of Fourier fit eye openness. Average eye openness during high contrast trials were fit with a 0.0167 Hz sinusoid, matching the frequency of the light modulations. The phase of the fit is plotted as the angle from 0; negative values indicate a lag whereas positive values indicate a lead relative to the light modulation. The amplitude of the modulation is plotted as the distance from the center. Points show the across-subject mean phase and amplitude, surrounded by the ± 2SEM bivariate ellipse. Light Flux is shown in black, Melanopsin in cyan, LMS in yellow, and S in blue.

**Figure 6:**
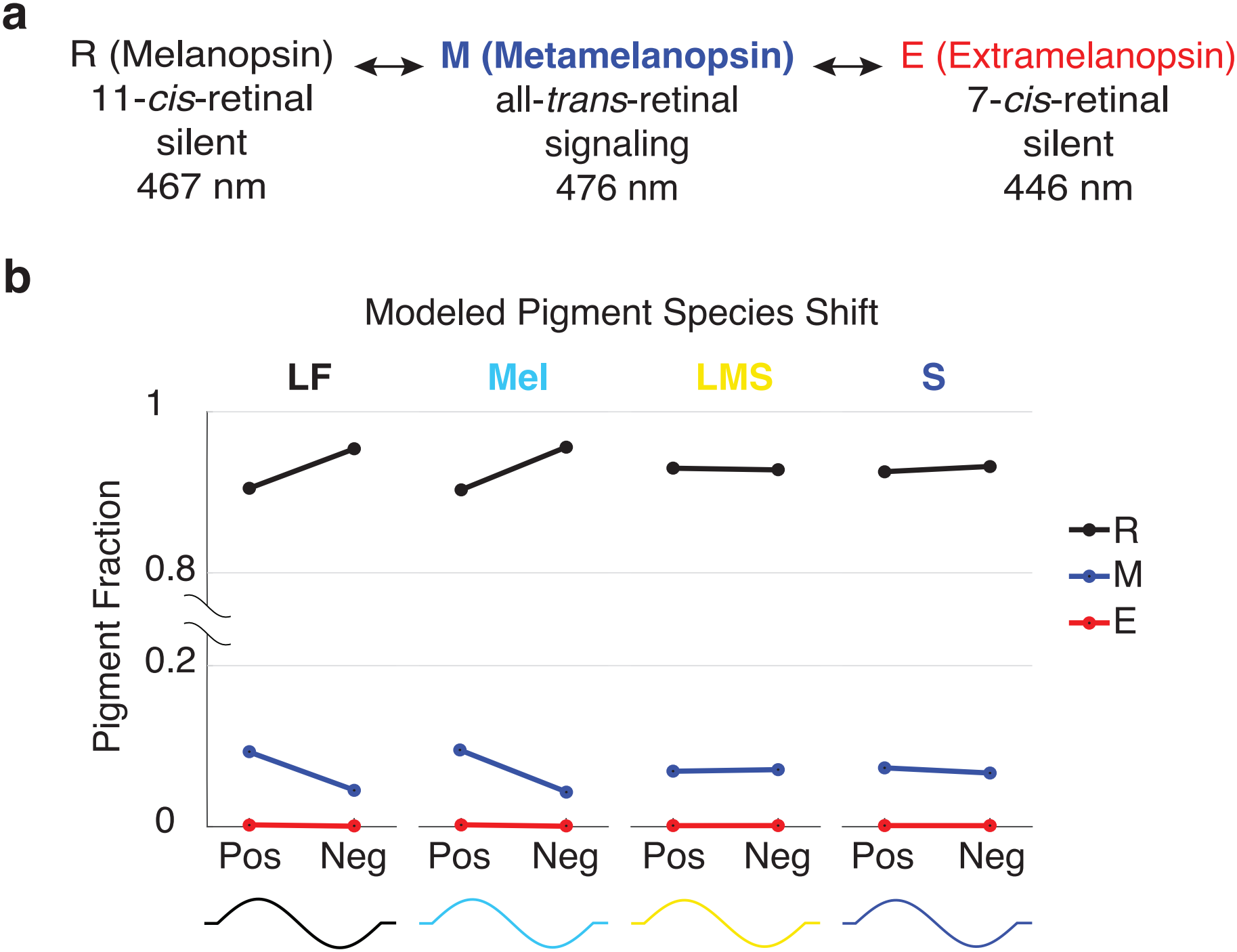
Distribution of species of melanopsin in response to spectral modulations. (a) Melanopsin has 3 forms, two of which are silent (melanopsin and extramelanopsin) and one of which is signaling (metamelanopsin). (b) The estimated proportion of the melanopsin species is plotted for the maximum (Pos) and minimum (Neg) of each high contrast modulation used in the experiment (melanopsin shown in black, metamelanopsin shown in blue, Extramelanopsin shown in red). Proportions were calculated from a stable equilibrium point at the background and allowed to reach equilibrium under a continuous presentation of the maximum or minimum contrast.

**Figure 7:**
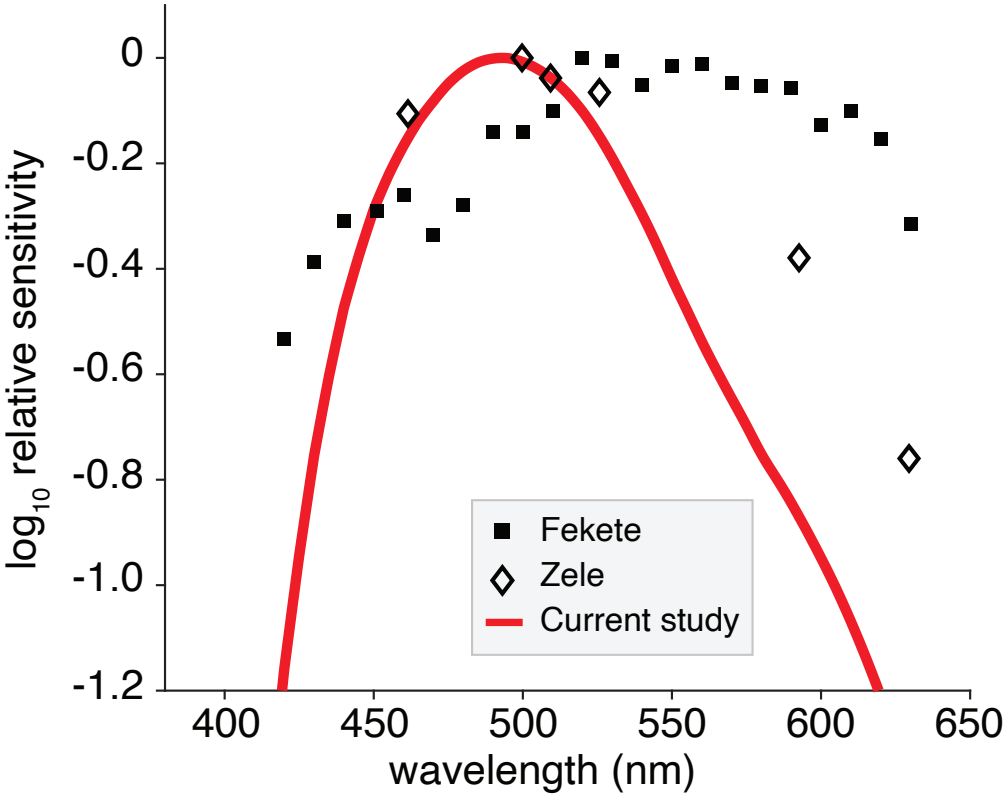
Action Spectrum Comparison. Digitized average results from Fekete 2010 (filled squares) and Zele 2021 (open diamonds) are shown. Fekete and colleagues measured subjective discomfort thresholds to a 2° diameter, narrow-band light source presented at 10° eccentricity against a dark background. Zele and colleagues used EMG to measure squint responses to monocularly-viewed, full-field narrow band light pulses from a dim background (results converted from radiometric units of quanta to energy. The modeled action spectrum predicted by our observed empirical weights on ipRGC inputs, calculated for the 10° cone energy fundamentals, is shown in red (weights 1.0, 0.2, and −0.1 for Mel, L+M, and S, respectively).

Intriguingly, these action spectra suggest that mid-wavelengths should be most uncomfortable to view, yet a growing number of studies report that “green” light provides relief in clinical photophobia and reduces headache frequency and severity in people with migraine (e.g., 26–31). Narrow band green light (as compared to darkness) increases isomerization in all photoreceptor classes, albeit with differential rates for the M and L cones, making it difficult to assign this effect to a particular retinal mechanism. More specifically, as M1 ipRGCs lack a known L–M chromatic opponent mechanism, it is unclear how to attribute a photo-analgesic effect of green light to the M1 ipRGC pathway alone.

### Subjective discomfort vs. reflexive blinking and squinting

While the degree of reflexive eye closure has been found to covary with reported discomfort across light intensity levels (2, 3, 6) these two measures can vary within and across individuals. We have shown previously, for example, that reflexive eye closure to light stimuli can differ in people with sub-types of migraine headache (33), despite equivalent reports of overt discomfort (5, 33). More broadly, cognitive and affective states can separately impact eye closure behavior and reports of somatosensory discomfort (34, 35). While we did not systematically collect subjective ratings in this study, participants spontaneously reported visual discomfort during the bright light conditions of Experiment 1, as well as fluctuating discomfort across changing spectral conditions in Experiment 2. Our personal experience is that the positive arm of the melanopsin modulation is uncomfortable to view. Future applications of the stimulation technique used here will be enriched by the simultaneous collection of objective measures of reflexive eye closure and subjective reports of visual discomfort.

### Future Directions & Translational Applications

Beyond advancing our basic understanding of the neurophysiology of discomfort from bright light, reflexive eye closure provides a valuable tool for characterizing individual variation in photosensitivity. We observed substantial individual differences in the psychometric function that relates light level to eye closure across our sample from the general population (Figures S3, S6). An understanding of the neural basis of this variation may have translational application.

Photophobia is a common symptom in neurological and ophthalmological disorders, including migraine, traumatic brain injury, corneal injury, uveitis, and meningitis (36). The mechanisms underlying clinical photophobia remain poorly understood, although increased sensitivity to ipRGC signals is suspected (37). Objective measurements of photoreceptor class weighting in the reflexive eye closure response could be used to tailor interventions, such as customized spectral filters, tinted contact lenses, or personalized electronic screen display profiles which maintain visibility while reducing discomfort.

## Methods

### Participants

Thirteen participants between the ages of 18 and 40 (mean age 24.6 ± 3.4 SD years) were recruited from the greater Philadelphia area and University of Pennsylvania campus. This study was approved by the University of Pennsylvania Institutional Review Board, and all participants provided written informed consent. Participants were excluded if they had a history of generalized epilepsy, active treatment for a disease of the eye, or ongoing symptoms from a recent concussion. Due to a recruitment error, we included one participant who is a red-green anomalous trichromat in Experiments 1 and 2, although not in Experiment 3. All other participants had normal trichromatic vision as judged by the Ishihara color plate test. Ten participants completed each experiment (after excluding 1 participant from Experiment 2 with excessive head movement during data collection). Eight participants completed both Experiments 1 and 2. Detailed participant demographics, as well as headache history and visual sensitivity scores, are presented in Supplementary Table 1.

### Stimulus Display Device

Visual stimuli were generated with a digital spectral integrator (CombiLED by Prizmatix, Holon, Israel) which consists of 8 narrow-band, fiber-coupled LEDs. The LEDs are current modulated with 12-bit (4096 levels) intensity resolution and a high temporal command resolution of 50 kHz. Calibration was performed with a PR670 spectroradiometer (PhotoResearch, Chatsworth, CA) to characterize the radiance across wavelengths. Based on this calibration, gamma corrections were applied with custom firmware.

Light emitted from the CombiLED was carried via fiberoptic cable with a Y splitter to the base of two custom 3D-printed light integrating spheres with viewing apertures (Figure 1a). The ends of the fiberoptic cables were hidden behind baffles. The interior surface of the spheres was coated in 4 layers of white spray paint (Behr enamel) to maximize brightness and uniformity of the stimulus; the outer surface of the spheres was coated in 3 layers of matte black paint. Winged rubber eyecups at the aperture blocked outside light and experiments were conducted in a dark room. The light integrating spheres were mounted on a rail, allowing participants to adjust the interpupillary distance between the spheres.

This device provided high spectral and temporal control over uniform full-field stimuli. We measured the spectral radiance of the interior surface of the spheres and converted this to photopic illuminance using the Sharpe Stockman 2005 CIE photopic luminous efficiency function (38) and the full visual hemifield (2π steradians).

High-speed video recordings of the eye were obtained using two infrared cameras (180 FPS) positioned at the rear of the spheres, oriented behind angled cold mirrors that obscured the cameras from the view of the participant. The system was controlled by custom on-device firmware and MATLAB code.

### Experiment 1: Squint response to intensity variation in broad-band light level

#### Trial structure

Participants first adapted for 2 minutes to the darkened interior of the spheres. During subsequent testing, participants were instructed to keep their eyes open and look straight ahead (though they could blink as needed). During each of many 30-second trials both light integrating spheres transitioned from all LEDs off to a spectrally broad-band illuminance level determined by the trial sequence. This transition was windowed by a half-cosine function over 0.5 s. Eye-tracking was recorded from the participant’s right eye 1 s prior to the illumination step until the end of the trial. During the trial, participants were asked to monitor for a brief, sudden decrement in the light level. These attention events occurred with 33.3% probability every 5 s, with the timing of the event uniformly distributed within the 5 s periods. Blink events could start as early as 2 s after trial onset and as late as 9.5 s before the end of the trial. The participant was to press a button in response to the event within 1.5 s; auditory feedback regarding detected and missed trials was provided (0.25 s duration, 750 Hz correct, 250 Hz incorrect). Each participant was presented an average of 34 detection events across all trials. Mean (across participant) detection performance in Experiment 1 was 0.96 with a range of 0.90 to 1.00. At the conclusion of each trial, the stimulus spheres returned to a darkened state. After a fixed inter-trial interval of 18s, the participant would press a key to advance to the next trial, which would start after a fixed delay of 1s. The mean (and standard deviation) of the duration of the inter-trial-interval (and thus re-adaptation to darkness) across participants was 22 ± 2s.

#### Session Structure

The experiment consisted of 26 trials presented over 15 minutes. Trials were presented in a fixed, pseudo-random order (39). After discarding the data from the first trial, the remaining 25 trials provided a fully counterbalanced order of illuminance levels (Figure S1). Five log-spaced background intensity levels between ∼1,000 and ∼16,000 lux (1007, 2014, 4027, 8055, or 16109) were each presented five times throughout the experiment. These light levels were obtained by equal multiplicative scaling of settings of all 8 of the LEDs in the CombiLED light source (*x, y* chromaticity 0.30, 0.33).

### Experiment 2: Modulate photoreceptor contrast

#### Photoreceptor Isolation

Bipolar spectral modulations were generated using the method of silent substitution, described previously (5, 24). Briefly, we generated sets of light spectra designed to target the distinct but overlapping spectral sensitivities of the cones and melanopsin, selectively maintaining constant activation of some photoreceptor classes while modulating activation of targeted photoreceptors. Modulations accounted for variation in lens spectral transmittance as a function of age. The Light Flux (LF), Melanopsin (Mel), and LMS modulations were achromatic as they nominally maintain the same level of cone excitation throughout the modulation. The Light Flux modulation simply scaled the background spectrum up or down, producing equal contrast on all photoreceptor classes (Mel, L, M, and S). The LMS modulation targeted the L+M luminance mechanism while maintaining constant melanopsin isomerization. The Melanopsin (Mel) modulation was achromatic and isoluminant and maintained constant activation of L, M, and S. The S modulation was isoluminant but chromatic, targeting the 2•S–[L+M] (blue-yellow) mechanism.

These spectral modulations were implemented around a background spectrum that was selected after an iterative search to maximize the available contrast on melanopsin. The chromaticity and illuminance of this background varied slightly between participants (due to variations in lens transmittance), but in all cases was close to neutral white (*x, y* chromaticity 0.33, 0.33) with an illuminance slightly greater than 7,000 lux. The radiance spectra of the stimuli for an example subject are provided in Figure S4.

#### Trial structure

On each of many 60 s trials, the light within the spheres underwent a 1/60 Hz sinusoidal, bipolar spectral modulation. The spectrum transitioned from the background to the stimulating and suppressing arms of the spectral profile before returning to the background. Participants performed the same light decrement attention task as in Experiment 1, although with a decreased event frequency (10% probability per 5 s period, starting immediately during the trial and ending 11.5 s before the end of the trial, with a uniform probability of starting in the first 3.5 s of the 5 s interval). Attention task response data were not recorded for one participant due to a technical error. For the remaining participants, on average, each participant was presented with a total of 63 attention events across all conditions. Out of the total of 571 events across all participants with data, only 1 attention event was missed.

#### Session Structure

Each of 4 sessions began with a 1-minute video recording of the eyes in darkness, followed by a 2-minute period of adaptation to the background light. Then, sixteen stimulus trials were presented in a random order. These stimuli were the four post-receptoral modulation directions (Light Flux, Mel, LMS, and S), at each of two photoreceptor contrast levels

(20% and 40% nominal contrast), presented with one of two sinusoidal phases (0 and π). The steady background spectrum was presented during self-timed breaks between trials. Sessions lasted 20–25 minutes. Two sessions were collected per study visit, with a 5-10 minute break between sessions. The IR cameras started recording 1 s prior to stimulus onset and stopped 1 s after stimulus offset. Participants listened to a brown noise recording over headphones throughout the session to mask sounds associated with the operation of the light source.

### Analysis

Infrared eye camera videos were processed with custom Python and MATLAB code.

Experiment 1 recorded monocular video from the right eye and Experiment 2 recorded binocular video. Each frame of the video was subjected to an elliptical crop to isolate the image of the eye. Image contrast and gamma was adjusted (contrast 1.2, gamma 1.5) prior to processing the videos with the pre-trained convolutional neural net PyLids (40) to identify the edges of the eyelids on each frame. The width of the palpebral fissure was calculated by identifying the distance in pixels between the upper and lower eyelids at the horizontal midpoint (Figure 1a).

Proportion eye closure as a function of time was obtained by normalizing the palpebral fissure width in pixels by the maximum (recorded in the dark) and minimum palpebral fissure width (during blinks) for each individual:

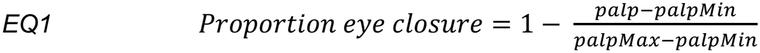

For Experiment 1, the proportion eye closure was averaged across the entire 30 s trial for the right eye. Results were then averaged across repeated trials and fit with a logistic sigmoid function with parameters for the 50% eye closure threshold and slope. Fitting was performed for each participant separately and for all participants together.

For Experiment 2, the eye closure vector was temporally smoothed with a centered, 5 s sliding average for each eye. Frames with tracking confidence below threshold (<0.5) or containing missing data were excluded prior to smoothing; the moving mean was computed over valid frames only within each window. At trial boundaries, window sizes were adaptively truncated to available samples. A small temporal offset between the left and right eye cameras was estimated using cross-correlation of the signals from the left and right eyes and then corrected. Results were then averaged over the left and right eyes. The data from trials that presented a modulation starting at π-phase were sign inverted before being averaged with trials collected with a 0-phase sinusoidal stimulus. The resulting across-trial average data were fit by Fourier regression at 1 cycle/minute to determine the phase and amplitude of the eye closure response. Data were then averaged across participants.

#### Kinetic Modeling of Tristable Melanopsin States

Following the tristable kinetic framework of Emanuel and Do (20), we modeled the relative transitions between the three functional states of mammalian melanopsin: ground-state R (11-*cis*; silent), metamelanopsin M (all-*trans*; signaling), and extramelanopsin E (7-*cis*; inactive). To test the effect of each of our modulations on transitions between silent (R and E) and signaling (M) states, we simulated changes in photopigment proportions from steady-state baseline to the positive and negative peaks of our sinusoidal contrast stimuli. First, we established a baseline adaptation state by simulating the pigment kinetics under the constant background spectral power distribution until the system reached equilibrium. Using this baseline as the initial state, we modeled the transitions between the R, M, and E states under the peak positive and negative excursions of each modulation direction.

The rate of melanopic transitions was calculated at each wavelength across the visible spectrum by multiplying three factors: 1) the light reaching the retina (spectral irradiance), 2) the probability that a molecule in a given state will successfully capture a photon of that wavelength (the extinction coefficient), and 3) the probability that capturing a photon succeeds in triggering the structural transition to the next state (quantum efficiency). We summed these wavelength-specific transition rates across the visible spectrum using Govardovskii nomograms to define the absorbance curves for each state (41), peaking (λmax) at 467 nm, 476 nm, and 446 nm for the R, M, and E states, respectively (19). Passive, light-independent thermal decay was also incorporated, with a recovery time constant of 122 s governing both the E to M and M to R pathways (20). The differential equations representing these system kinetics were solved using Euler integration with time steps of 10 ms until the pigment state fractions converged to a stable local equilibrium, yielding the final predicted proportions of active R, M, and E forms of melanopsin under each stimulus condition.

#### Photophobia action spectra comparison

Based on the amplitude and sign of the eye closure Fourier fits described above for each photoreceptor input type (S, L+M, and Mel), we built a model to estimate the relative contribution of each photoreceptor pathway. The model adjusted parameters for the photoreceptor weights and overall response size until the predicted eye-closure responses matched the measured ones as closely as possible, giving more weight to cleaner measurements (minimizing the SEM-weighted L2-norm error with MATLAB’s fmincon optimization). Individual parameter estimates were subsequently averaged across participants to report group-level means and standard errors. These empirical weights were used to build an M1-IPRGC based action spectrum model for comparison with a previously-measured action spectrum (6).

## Author Contributions

Conceptualization: Geoffrey K. Aguirre.

Data curation: Zachary J. Kelly and Geoffrey K. Aguirre. Formal analysis: Samantha A. Montoya.

Funding acquisition: Geoffrey K. Aguirre. Investigation: Ruby S. Bouhassira.

Project administration: Ruby S. Bouhassira.

Software: Samantha A. Montoya, Ruby S. Bouhassira, and Zachary J. Kelly. Visualization: Samantha A. Montoya.

Writing -original draft: Samantha A. Montoya.

Writing -review & editing: Samantha A. Montoya and Geoffrey K. Aguirre.

## Acknowledgee contributions

Investigation: Julia Marina Matin.

