## Supplement for "Melanopsin provides the principal signal for reflexive squinting to bright light in humans"

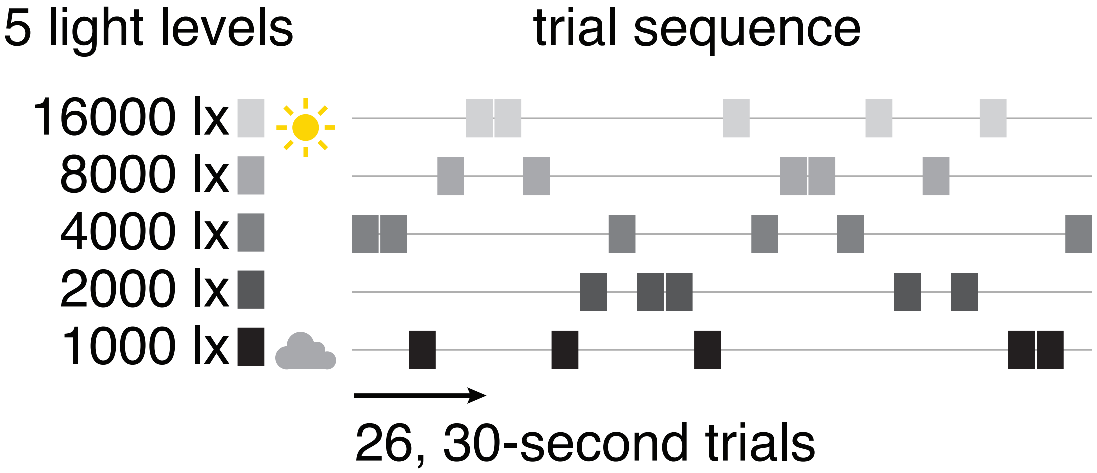


*Figure 1 Supplemental: Experiment 1 conditions and counterbalanced trial sequence. Five illuminance levels logarithmically spaced between 1000 (black bars) and 16000 (light gray bars) lux were presented in a series of 26, 30-second trials. The counter-balanced sequence is shown. Each condition is preceded by every other condition, starting with the middle illuminance level. The measurement from the first trial was discarded, leaving 5 trials per condition.*

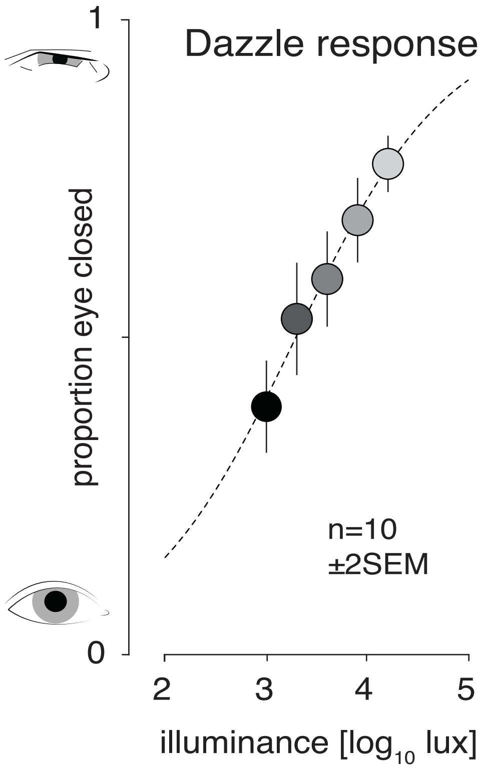

*Figure 2 Supplemental: Results from Experiment 1 during the dazzle period of the response. The average proportion eye closure (1-eye openness) during the first 5 seconds of the light stimulus is plotted for $log_{10}$ illuminance. The proportion eye closure was fit by a two-parameter logistic function (dashed line).*

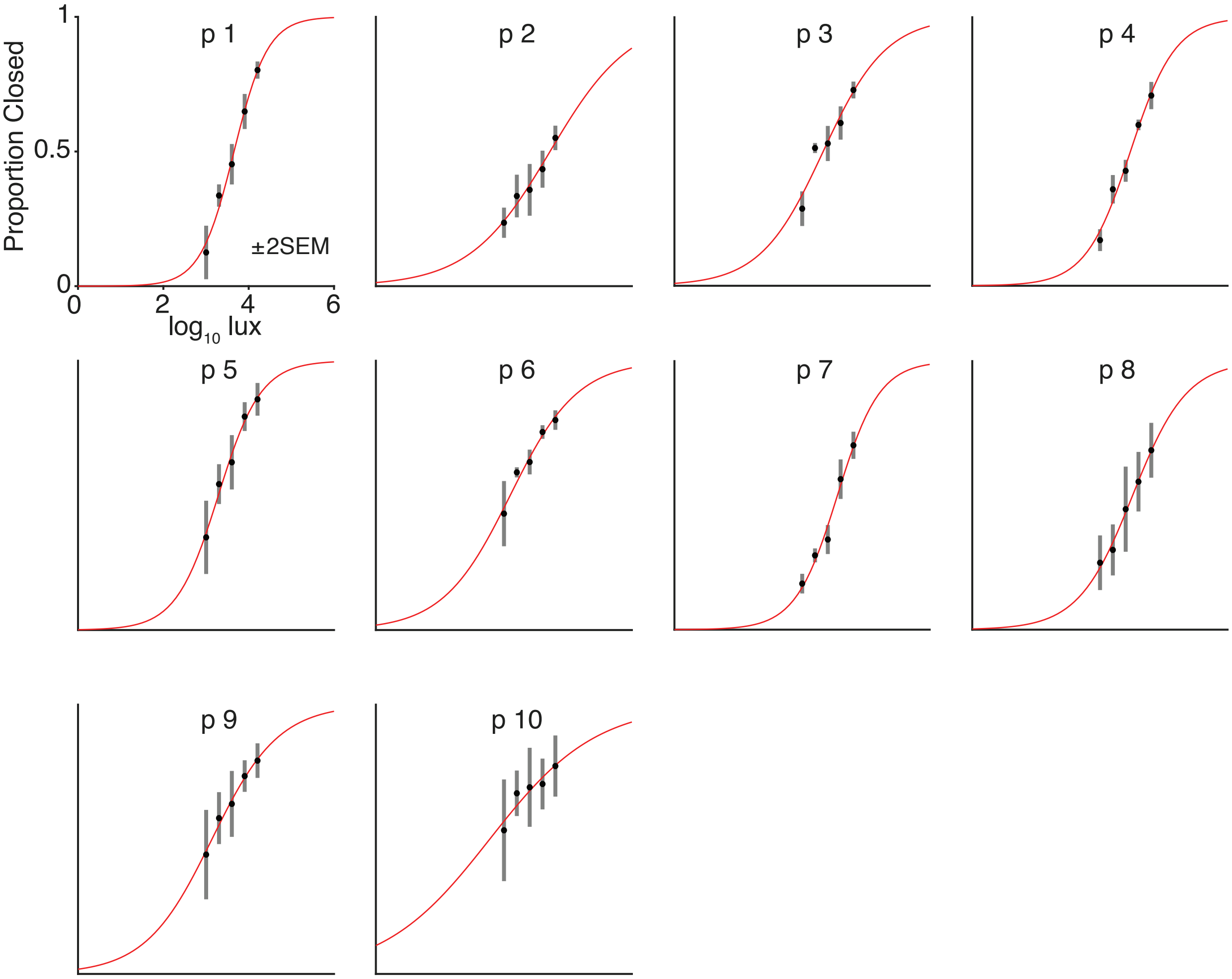



*Figure 3 Supplemental: Individual light level psychometric functions for eye closure in response to increasing illuminance. Mean eye closure (black dots $\pm 2$ SEM) across the 5 trials from 5-30 seconds is plotted for each illuminance, on a logarithmic x axis. Psychometric functions (red) are fit to each participant’s data with 2 parameters (logarithmic sigmoid).*

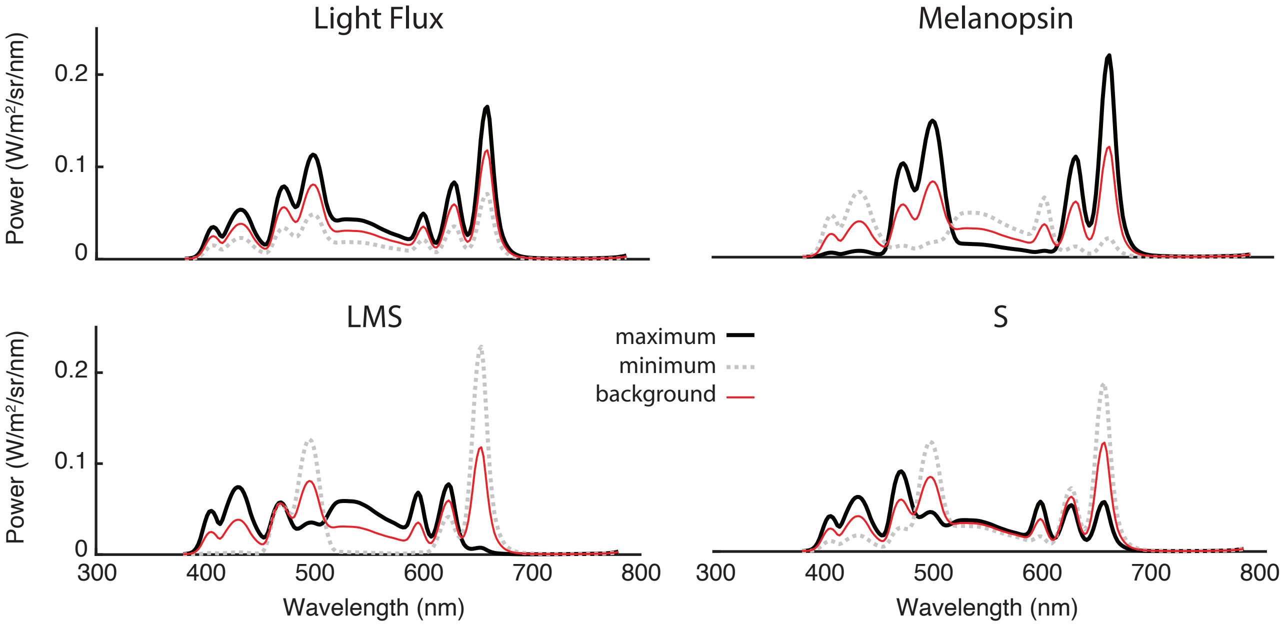



*Figure 4 Supplemental: Radiance spectra of stimuli presented in Experiment 2 for an example participant. The same background (plotted in red) was used in all conditions. Around this background, the spectral radiance was varied to produce a sinusoidal contrast modulation on the photoreceptor classes of interest (inset). The spectral radiance to produce the maximum (black lines) and minimum (dashed gray lines) in the 40% bipolar contrast condition are shown for Light Flux, Melanopsin, LMS, and S targeted modulations. The precise spectra used varied for each participant after accounting for age-related differences in lens transmittance.*

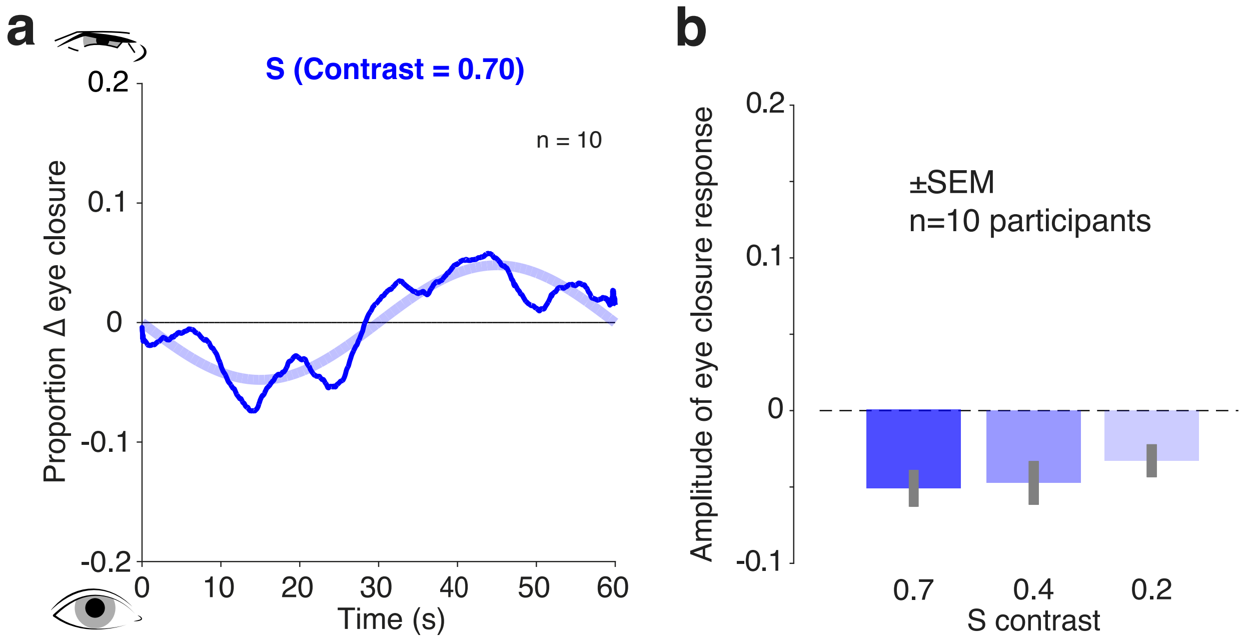

*Figure 5 Supplemental: In Experiment 3, eye closure was measured in 10 individuals in response to 60-second sinusoidal modulation that produced 0.7 contrast on S cones. The experimental design was otherwise the same as Experiment 2. (a) The change in eye closure was temporally smoothed, then averaged across repeated trials, phases (by inverting antiphase trials), and participants (solid blue line). The Fourier Fit modulation is shown in a low opacity blue line. (b) the amplitude of the Fourier Fit is shown for this 0.7 contrast modulation, and for the 0.4, and 0.2 contrast conditions from Experiment 2 reported in the main text.*

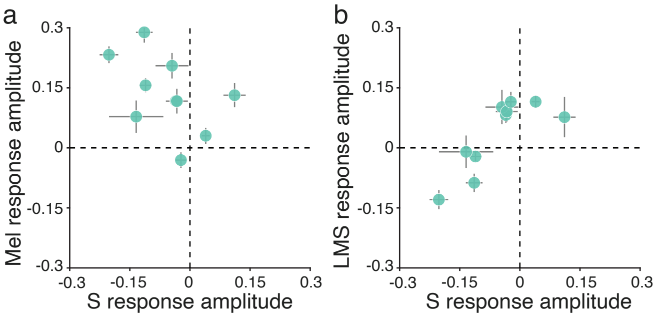


*Figure 6 Supplemental: High contrast individual Fourier fit amplitudes. (a) S cone amplitude vs Mel response amplitude (high contrast trials only) is plotted for each participant as a teal dot ±1SEM. (b) S cone amplitude vs LMS response amplitude (high contrast trials only) is plotted for each participant as a teal dot ±1SEM.*

| Participant # | Age | Sex | Race | Ethnicity | Colorblind | Refractive Correction | CHYPS | Migraine Status | Experiments |
| --- | --- | --- | --- | --- | --- | --- | --- | --- | --- |
| **1** | 28 | F | White | Hispanic or Latino | No | Yes, glasses | 36 | Migraine w/aura | 1,2,3 |
| **2** | 23 | F | White | Not Hispanic or Latino | No | Yes, glasses | 3 | No headache | 1,2,3 |
| **3** | 24 | F | White | Hispanic or Latino | No | No | 5 | No headache | 1,2 |
| **4** | 23 | F | Asian | Not Hispanic or Latino | No | No | 2 | No headache | 1 |
| **5** | 30 | F | Asian | Not Hispanic or Latino | No | Yes, glasses or contacts | 5 | No headache | 1,2,3 |
| **6** | 23 | M | White | Not Hispanic or Latino | No | Yes, glasses | 3 | Probable migraine w/o aura | 1,2,3 |
| **7** | 30 | M | White | Not Hispanic or Latino | Yes (red-green) | No | 5 | Probable migraine w/o aura | 1,2 |
| **8** | 21 | M | White | Not Hispanic or Latino | No | No | 1 | No headache | 1,2,3 |
| **9** | 22 | F | Asian | Not Hispanic or Latino | No | Yes, glasses or contacts | 1 | No headache | 1,2,3 |
| **10** | 18 | F | Asian | Not Hispanic or Latino | No | Yes, glasses or contacts | 1 | No headache | 1 |
| **11** | 19 | F | Asian | Not Hispanic or Latino | No | No | 1 | No headache | 2,3 |
| **12** | 25 | F | White | Not Hispanic or Latino | No | Yes, glasses | 9 | Migraine w/out aura | 2,3 |
| **13** | 25 | F | White | Not Hispanic or Latino | No | Yes, glasses or contacts | 4 | No headache | 3 |
| **14** | 27 | M | White | Not Hispanic or Latino | No | Yes, glasses | 4 | No headache | 3 |

*Table 1 Supplemental: Participant demographics. Participant age (years), sex assigned at birth, race, ethnicity, color vision status, and habitual refractive correction are shown; gender identity aligned with sex assigned at birth across all participants. Photophobia symptoms were measured with the Cardiff Hypersensitivity Scale (CHYPS) (1) for which scores above 17 constitute clinical photophobia and values below 6 indicate no photophobia. Migraine status was determined by the Penn Online Evaluation of Migraine (POEM) version 3.3 survey (2). Each experiment included 10 participants, with individual participation across experiments noted in the experiment column: Experiment 1 (light-level threshold), Experiment 2 (targeted photoreceptor modulation), and Experiment 3 (extension of Experiment 2 with higher S-cone contrast). Data collected from participant 10 were excluded from Experiment 2 due to excessive head movement and eye-tracking loss in more than 50% of videos.*
